# 3D droplet bioprinting enables controlled spatial positioning of *Pseudomonas aeruginosa* on differentiated human airway epithelial cultures

**DOI:** 10.64898/2026.12.15.773247

**Authors:** Sarah Fusco, Asha M. Rudjord-Levann, Giorgio Scordo, Albert Fuglsang-Madsen, Sing Teng Chua, Jenny Emnéus, Michael Kühl, Søren Molin, Helle Krogh Johansen

**Affiliations:** Department of Clinical Microbiology 9301, Rigshospitalet, 2100 Copenhagen Ø, Denmark; Department of Electronic Engineering, University of Rome Tor Vergata, 00133 Rome, Italy; Department of Biology, University of Copenhagen, 2100 Copenhagen Ø, Denmark; Department of Health Technology, Technical University of Denmark, 2800 Kgs. Lyngby, Denmark; BRIGHT, Technical University of Denmark, 2800 Kgs. Lyngby, Denmark; Department of Clinical Medicine, SUND, University of Copenhagen, 2200 Copenhagen N, Denmark

**Author notes:** These authors contributed equally (Sarah Fusco, Asha M. Rudjord-Levann). Correspondence (A.M.R.L.), (H.K.J.).

**Keywords:** 3D bioprinting, *Pseudomonas aeruginosa*, spatial microbiology, air-liquid interface culture, airway infection model, host-pathogen interactions

## Abstract

Spatial organization within microbial communities influences bacterial interactions, adaptation, and infection dynamics, yet remains poorly understood in physiologically relevant infection models. In chronic respiratory infections, particularly those associated with cystic fibrosis, *Pseudomonas aeruginosa* populations exhibit substantial phenotypic diversity and coexist within spatially structured microbial communities. Here microbial interactions influence bacterial behaviour and virulence, including quorum sensing and biofilm formation. However, current *in vitro* airway infection models rely on bulk inoculation approaches and therefore lack spatial control over bacterial deposition. This restricts the ability to systematically investigate spatially resolved microbial interactions within a human airway environment.

To address this challenge, we developed a three-dimensional (3D) droplet bacterial bioprinting method that enables controlled spatial deposition of *P. aeruginosa* onto differentiated human airway epithelial cultures grown at the air–liquid interface (ALI). This method was optimized through systematic evaluation of bioink performance and compatibility with differentiated airway epithelial cultures. An alginate bioink formulation and printing parameters were identified that supported reproducible droplet deposition and compatibility with the ALI model. Importantly, infection outcomes were comparable to those obtained by conventional bacterial inoculation by pipetting, demonstrating that the printing process itself does not interfere with the measured infection dynamics. Together, this work establishes a reproducible and versatile platform for introducing controlled spatial organization to human airway infection models and provides a foundation for investigating how spatial microbial organization influences bacterial behaviour and host-pathogen interactions during respiratory infections. The platform allows establishment of spatially defined microbial populations on differentiated airway epithelial cultures, enabling systematic investigation of how spatial organization influences bacterial interactions and host–pathogen responses.

## Introduction

The organization of bacteria plays a fundamental role in shaping microbial interactions, community structure, and infection dynamics^1,2^. Spatial arrangement influences communication between neighbouring cells, access to shared resources, competitive interactions, and the emergence of distinct ecological niches within microbial communities^2–4^. As a result, spatial structure is increasingly recognized as a key determinant of microbial behaviour across both environmental and host-associated systems^2^.

*Pseudomonas aeruginosa* is an opportunistic pathogen and a major cause of chronic airway infections in individuals with respiratory diseases such as cystic fibrosis (CF)^5^. Within the CF airways, *P. aeruginosa* populations undergo extensive adaptive diversification, resulting in distinct subpopulations that coexist over prolonged periods of infection^6–8^. These populations occupy heterogeneous microenvironments characterized by local variations in oxygen availability, nutrient composition, immune activity, and antimicrobial exposure^5,9^. Such structured conditions promote diversification and contribute to substantial differences among coexisting bacterial populations in terms of quorum sensing, virulence factor production, metabolism, antibiotic susceptibility, and cooperative behaviours^7,10^. Consequently, spatial organization is increasingly viewed as an important factor shaping microbial interactions and infection dynamics during chronic airway infection^2,8^.

Traditional *in vitro* approaches used to investigate bacterial interactions, including planktonic cultures and biofilm models, have provided important insights into microbial behaviour, social interactions, and strain-specific fitness differences^3,11^. However, these systems generally rely on homogeneous inoculation strategies and do not recapitulate the structural and microenvironmental heterogeneity encountered within host tissues^2,4^. As a result, they provide limited opportunities to experimentally investigate how defined spatial organization influences microbial behaviour under physiologically relevant conditions.

To improve physiological relevance, human airway epithelial models cultured at the air-liquid interface (ALI) have been used to investigate host-pathogen interactions^12–15^. These models reproduce key structural and functional features of the airway epithelium, including cellular differentiation, mucus production, and barrier formation, and have provided valuable insights into bacterial colonization, epithelial responses, virulence regulation, and infection-associated adaptation^13,15–17^. Nevertheless, infection of ALI cultures is typically initiated by bulk inoculation, distributing bacteria across the epithelial surface without control over their positioning. Consequently, while ALI models successfully capture many aspects of the host environment, they do not readily permit controlled investigations of spatially organized microbial communities. This limitation restricts experimental investigations of how spatial organization itself influences microbial behaviour and host-pathogen interactions within a physiologically relevant airway environment.

Recent advances in three-dimensional (3D) bioprinting offer a potential solution to this limitation^18^. Bioprinting technologies enable precise deposition of biological materials and have increasingly been applied to improve 3D cell cultivation and modelling complex biological systems^18–20^. Previous studies have demonstrated controlled spatial positioning of bacterial populations within engineered matrices and shown that microscale spatial structure can influence interaction outcomes between neighbouring bacterial communities^4,21^. Furthermore, bacterial biofilms have been bioprinted onto epithelial cell surfaces, illustrating the potential of bioprinting approaches for infection modelling^22^. Compared with conventional extrusion-based bioprinting, droplet-based bioprinting allows for the deposition of small volumes of bioink with high precision, hereby providing greater control over the location and quantity of deposited material. Moreover, droplet-based bioprinting exhibits reduced shear stress leading to increased viability of printed cells, with the ability to perform non-contact deposition being particularly advantageous for printing onto delicate epithelial surface, where minimal mechanical disturbance is critical^23^.

However, translating bacterial bioprinting to differentiated human airway epithelial cultures presents additional methodological challenges. These include identifying biocompatible bioink formulations and printing conditions that enable reproducible bacterial deposition, while maintaining the structural and functional integrity of the underlying epithelial tissue^22^. Thus, controlled spatial deposition of bacterial populations directly onto differentiated human airway epithelial cultures has remained largely unexplored. Here, we developed and optimized a 3D droplet bacterial bioprinting approach for controlled deposition of *P. aeruginosa* onto differentiated human airway epithelial ALI cultures. To establish conditions suitable for infection studies, we systematically evaluated bioink rheology, droplet formation, print fidelity, and epithelial biocompatibility. We further compared bioprinted and conventionally inoculated infections to determine whether the printing process itself altered infection outcomes. This work establishes a reproducible platform for introducing defined spatial heterogeneity into physiologically relevant airway infection models and provides a foundation for future investigations of how structured organization influences bacterial behaviour and host-pathogen interactions during chronic respiratory infection.

## Methods

### Alginate bioink formulations

Alginate bioink formulations were prepared by dissolving sodium alginate in phosphate-buffered saline (PBS, pH 7.4) to generate sodium alginate stock solutions of 1%, 2%, 3%, and 4% (w/v) sodium alginate. Separately, a 0.4% (w/v) calcium chloride (CaCl_2_) solution was prepared in Milli-Q (MQ) water. Solutions were mixed 1:1 to generate the bioink formulations as previously described ^22,28^. Throughout the manuscript, bioink formulations are referred to according to the concentration of the original sodium alginate stock solution prior to mixing. All bioink formulations were sterilized by autoclaving prior to use.

### 3D droplet bacterial bioprinting and droplet formation analysis

3D droplet bacterial bioprinting was performed using the commercial bioprinter BIO X™ Bioprinter (CELLINK) maintained at 37°C. Printing parameters were designed using DNA Studio 4 (CELLINK), with predefined coded distances (CD1-CD3) used to evaluate droplet spacing. Aseptic conditions were maintained using the printer’s built-in UV sterilization program, and all equipment, including syringes, nozzles, and spatulas, was sterilized by autoclaving prior to use. Prepared bioink formulations were loaded into 500-µL gastight syringes (Hamilton, Cat. No. 81220), which were mounted and calibrated according to the manufacturer’s instructions. Blunt dispensing needles (20G, 22G, and 25G; CELLINK, Cat. No. NZ5201005001, NZ5221005001, and NZ5251005001, respectively) with a total length of 43 mm were used for bioprinting. The bioink was dispensed using a volumetric syringe-based extrusion system at a flow rate of 22,000 nL s^-1^, depositing 1 µL per droplet. Complete printer instructions and G-codes are provided in Supplementary Methods S2-S3 and Supplementary Data S1-S2. Droplet diameter and droplet-to-droplet spacing on plastic surfaces and BCi-NS1.1 cell monolayers were evaluated by light microscopy using a Discovery V12 stereomicroscope (Carl Zeiss) equipped with a 10×/23 objective. Images were analysed using Fiji (ImageJ v2.16.0/1.54p).

### Rheological characterization of bioink

Rheological analyses were performed to characterize the viscosity profiles of the bioink formulations in accordance with previously established methodologies^24^. To minimize time-dependent viscosity variation, bioink formulations were freshly prepared prior to measurement. Viscosity measurements were performed using a Discovery Hybrid Rheometer (DHR; TA Instruments) equipped with a drag cup motor. Samples were analysed using a double-plate geometry (40 mm diameter). All measurements were conducted at 25°C. A steady shear-rate sweep was ranging from 0.1–1000 s⁻¹ was applied to evaluate viscosity behaviour across physiologically relevant shear conditions. Samples were equilibrated for 60 s prior to analysis. Viscosity (Pa·s) was recorded as a function of shear rate (s⁻¹), and all measurements were performed in triplicate.

### Air-liquid interface (ALI) cultures

The human telomerase reverse transcriptase (TERT)-immortalized BCi-NS1.1 airway basal epithelial cell line was generated previously^27^. ALI cultures were established using BCi-NS1.1 cells as previously described^15^. In brief, cells were seeded on 24-well Transwell® inserts (0.4 μm pore size; Corning Costar, Cat. No. 3526) pre-coated with collagen type-I, (Gibco, Cat. No. A1048301). A total of 1.5 x 10^5^ cells were seeded per insert in 200 µL PneumaCult™-ExPlus medium, supplemented with PneumaCult™-ExPlus 50x Supplement (STEMCELL Technologies, Cat. No. 05040), 10 µM Y-27632 dihydrochloride (ROCK inhibitor, Tocris Biosciences Cat. No. 1254) and 96 ng mL^-1^ hydrocortisone (STEMCELL Technologies, Cat. No. 07925) in the apical compartment. The basolateral compartment contained 400 µL of the same medium. Cultures were maintained at 37°C with 5% CO_2_ in a humidified incubator. After 3 days, apical medium was removed to establish the air-liquid interface. The basolateral medium was replaced with 400 μL PneumaCult™-ALI basal medium supplemented with PneumaCult™-ALI 10x supplement and PneumaCult™-ALI maintenance 100x supplement (STEMCELL Technologies, Cat. No. 05001), and 4 μg mL^-1^ heparin (STEMCELL Technologies, Cat. No. 07980), and 480 ng mL^-1^ hydrocortisone (STEMCELL Technologies, Cat. No. 07925). Basolateral medium was refreshed every second day. ALI cultures were maintained under standard conditions until fully differentiated, approximately 28 days.

### Bacterial strains and culture conditions

*P. aeruginosa* PAO1 tagged with green fluorescent protein (GFP) (PAO1-GFP) was generated as previously described^29^. Glycerol stocks (50% v/v) were maintained at - 80°C. PAO1-GFP was streaked onto lysogeny broth (LB) agar (Lennox; Sigma-Aldrich, Cat. No. L7025) and incubated overnight at 37°C. Single colonies were inoculated into LB broth (Lennox; Sigma-Aldrich, Cat. No. L3022) and cultured overnight at 37°C with shaking at 250 rpm. Overnight cultures were diluted 1:10, in fresh LB broth and adjusted to an OD_600_ of 0.05. Cultures were subsequently incubated for 3 h at 37°C with shaking at 250 rpm. Bacterial cultures (1 mL) were centrifuged at 5000 × g for 5 min, and pellets were resuspended in PBS to a final concentration of 10^5^ CFU mL^-1^. This suspension was subsequently used to prepare the bacterial inocula for ALI infection experiments.

### Bacterial biocompatibility assay

The effect of alginate bioink formulations on bacterial viability was assessed by CFU quantification. LB agar plates were coated with 500 µL of 1%, 2%, 3% or 4% bioink and allowed to dry for 20 min at room temperature. Ten-fold bacterial dilutions (1 x 10⁵ CFU mL^-1^) were spotted onto the plates in 10 µL volumes and plated in triplicate. Negative controls consisted of uncoated LB plates and bioink-coated plates without bacteria. Plates were incubated overnight at 37°C, and CFUs were quantified manually the following day.

### ALI bioink biocompatibility assay

Bioink biocompatibility was assessed by applying 10 µL of bioink, to the apical surface of ALI cultures. Control cultures received 10 µL of PBS. ALI cultures were incubated under standard conditions for 14 hr, corresponding to previously established PAO1 infection protocol employing an inoculum of 10^3^ CFU per ALI culture^12^. Following incubation, epithelial integrity, inflammatory responses, cytotoxicity, viability, and epithelial morphology were assessed as described below.

### ALI infection assays

For infection assays, bacterial suspensions were prepared in alginate bioink and delivered either by 3D bioprinting or conventional pipetting. Initial experimental design was based on a previously established ALI infection protocol employing an inoculum of 10^3^ CFU and 14 h infection period. However, the minimum reproducible bioink droplet volume achievable using the bioprinting platform was 1 µL. Consequently, bacterial suspensions were adjusted to 10^5^ CFU/mL, resulting in deposition of 10^2^ CFU per printed droplet. To maintain experimentally established infection conditions for this lower inoculum, infection assays were performed using 16 h incubation period. Thus, ALI cultures were infected with 100 CFU of PAO1-GFP suspended in bioink and incubated under standard conditions for 16 hr. Epithelial integrity was monitored by measuring transepithelial electrical resistance (TEER) using the Epithelial Volt/Ohm (TEER) Meter, EVOM^2^, equipped with STX2 chopstick electrode (World Precision Instruments, Cat. No. EVOM2). TEER was measured immediately prior to infection (0 h) and at the end of infection period (16 h). During measurements, the electrode was submerged into 200 µL PBS in the apical compartment and 400 µL culture medium in the basolateral compartment. TEER values were reported as area-corrected Ω·cm^2^. At the end of infection, basolateral medium was collected for analysis of lactate dehydrogenase (LDH) release (CyQUANT™ LDH; Invitrogen, Cat. No. C20301), Interleukin-8 (IL-8) secretion (Human IL-8/CXCL8 ELISA; R&D Systems, Cat. No. DY208) and bacterial enumeration by CFU quantification. Apical PBS was similarly collected for CFU determination. ALI cultures were subsequently processed for either tissue-attached CFU quantification or immunofluorescence staining. For quantification of tissue-associated bacteria, 200 µL of 0.1% Triton X-100 (Sigma-Aldrich, Cat. No. T8787) was added to the apical compartment, and cultures were disrupted using a cell scraper (Corning®, Cat. No. CLS3008). Resulting suspensions were serially diluted and plated on LB agar plates. Plates were incubated at room temperature for 48 h after which CFUs were quantified manually.

### Lactate dehydrogenase (LDH) cytotoxicity assay

Cytotoxicity was assessed by quantification of lactate dehydrogenase (LDH) release using the CyQUANT™ LDH Cytotoxicity Assay Kit (Invitrogen, Cat. No. C20301) according to manufacturer’s instructions. Basolateral culture medium samples were analysed in three technical replicates. Absorbance was measured at 490 nm and 680 nm using a BioTek ELx808 microplate reader (BioTek Instruments) and LDH release was calculated according to manufacturer’s recommendation.

### Interleukin-8 (IL-8) analysis

IL-8 secretion was quantified using the Human IL-8/CXCL8 ELISA kit (R&D Systems, Cat. No. DY208) according to manufacturer’s instructions. Basolateral culture medium samples were diluted 1:10 and analysed in three technical replicates. Absorbance was measured at 450 nm with wavelength correction at 540 nm using a microplate reader.

### Immunofluorescence staining and confocal microscopy

For immunofluorescence staining, ALI cultures were rinsed with PBS and fixed with 4% paraformaldehyde (PFA; Electron aqueous solution, Cat. No. 1578100) added to both the apical and basolateral compartments for 20 min at 4°C. Following three PBS washes, samples were permeabilized and blocked for 1 h at room temperature in PBS containing 3% bovine serum albumin (BSA; Sigma-Aldrich, Cat. No. A3059), 1% saponin (Sigma-Aldrich, Cat. No. 84510) and 1% Triton X-100 (Sigma-Aldrich, Cat. No. T8787). Primary antibodies included rabbit anti-ZO-1 IgG (Invitrogen, Cat. No. 61-7300) and mouse anti-MUC5AC IgG (Invitrogen, Cat. No. MA512178) both used at dilution of 1:100. Secondary antibodies included Alexa Fluor^TM^ 546 goat anti-rabbit IgG (H+L) (Invitrogen, Cat. No. A11035) and Alexa Fluor^TM^ 594 goat anti-mouse (Invitrogen, Cat. No. A11005) both used at a 1:500 dilution. Additional stains included Alexa Fluor™ Phalloidin 488 (Invitrogen, Cat. No. A12379), Alexa Fluor™ Phalloidin 555 (Invitrogen, Cat. No. A34055), Alexa Fluor™ Phalloidin 647 (Invitrogen, Cat. No. A22287), at a dilution of 1:400, and DAPI (Thermo Scientific, Cat. No. 62248), at a dilution 1:1000. All antibodies and dyes were diluted in PBS containing 3% bovine serum albumin (BSA; Sigma-Aldrich, Cat. No. A3059), 1% saponin (Sigma-Aldrich, Cat. No. 84510). For primary antibody staining, 100 µL antibody solution was added to the apical compartment and 400 µL antibody-free staining solution to the basolateral compartment, followed by overnight incubation at 4°C. After three PBS washes, ALI cultures were incubated with secondary antibodies and dyes for 2 h at room temperature in the dark. Samples were subsequently washed three times with PBS, and membranes were excised and mounted on microscope slide using VECTASHIELD® Antifade Mounting Medium (Vector Laboratories Cat. No. H-1000-10). Images were acquired using a Leica Stellaris 8 confocal microscope and analysed in Fiji (ImageJ v2.16.0/1.54p).

### Live/dead viability staining

Bioink biocompatibility was assessed in ALI cultures using the LIVE/DEAD^TM^ Fixable Blue Dead Cell Stain Kit (ThermoFisher, Cat. No. L34961) according to the manufacturer’s instructions. ALI cultures were rinsed three times with PBS and incubated with the reconstituted fluorescent dye for 30 min at room temperature in the dark. Following incubation, ALI cultures were rinsed with PBS, and membranes were excised and mounted onto microscope glass microscope slides using VECTASHIELD® Antifade Mounting Medium (Vector Laboratories Cat. No. H-1000-10). Images were acquired using a Leica Stellaris 8 confocal microscope, acquiring paired fluorescence and bright field images from the same field of view. LIVE/DEAD-positive cells were identified based on fluorescence, while total cell numbers were determined based on corresponding brightfield images. Images were subdivided into smaller regions to facilitate systematic manual cell counting performed using ImageJ2 (v2.16.0/1.54p), and the percentage of dead cells was calculated relative to the total cell counts.

### Statistical analysis

All statistical analyses were performed with GraphPad Prism (v.10.6.1). Unless otherwise stated, experiments were performed using three independent biological replicates, each consisting of a minimum of three technical replicates. Data are presented as mean ± standard deviation (SD). Differences between groups were assessed using the statistical test indicated in the corresponding figure legends. Statistical significance was defined as p < 0.05. Where applicable, connecting letters were used to indicate statistical groupings, with groups sharing a letter considered not significantly different and groups assigned different letters considered significantly different.

## Results

### Optimization of bioink formulation and printing parameters for high-fidelity bacterial bioprinting

Achieving reproducible 3D droplet bacterial bioprinting requires optimization of both bioink properties and printing parameters. Therefore, we first characterized the rheological properties of bioink formulations consisting of sodium alginate (1-4%) supplemented with calcium chloride (0.4%) (Fig. 1a). All bioink formulations exhibited shear-thinning behaviour, while increasing alginate concentration resulted in progressively higher viscosity (Fig. 1b). The 4% alginate bioink formulation exhibited the highest viscosity and was associated with nozzle clogging during printing, consistent with reduced printability at higher viscosity. Therefore, the 3% alginate formulation was selected for subsequent optimization experiments as it provided a favourable balance between viscosity and printability. Additional evaluation demonstrated that droplet diameter increased with increasing printing pressure and decreased with increasing alginate concentration (Fig. S1). These findings are consistent with the rheological characterization of the bioink formulations and further illustrate the influence of bioink composition on droplet formation. All subsequent bioprinting was done using a volumetric syringe-based extrusion system without applying any pressure. To optimize droplet formation, bioink containing 3% alginate was bioprinted using needle gauge sizes of 20G, 22G, and 25G. While no significant differences in droplet diameter were observed between needle sizes, printing reproducibility differed. The 22G needle produced the lowest droplet-to-droplet variation (2.0%) compared with the 20G (4.4%) and 25G (2.9%) needles and was therefore selected for further experiments (Fig. 1c).

**Figure 1.**
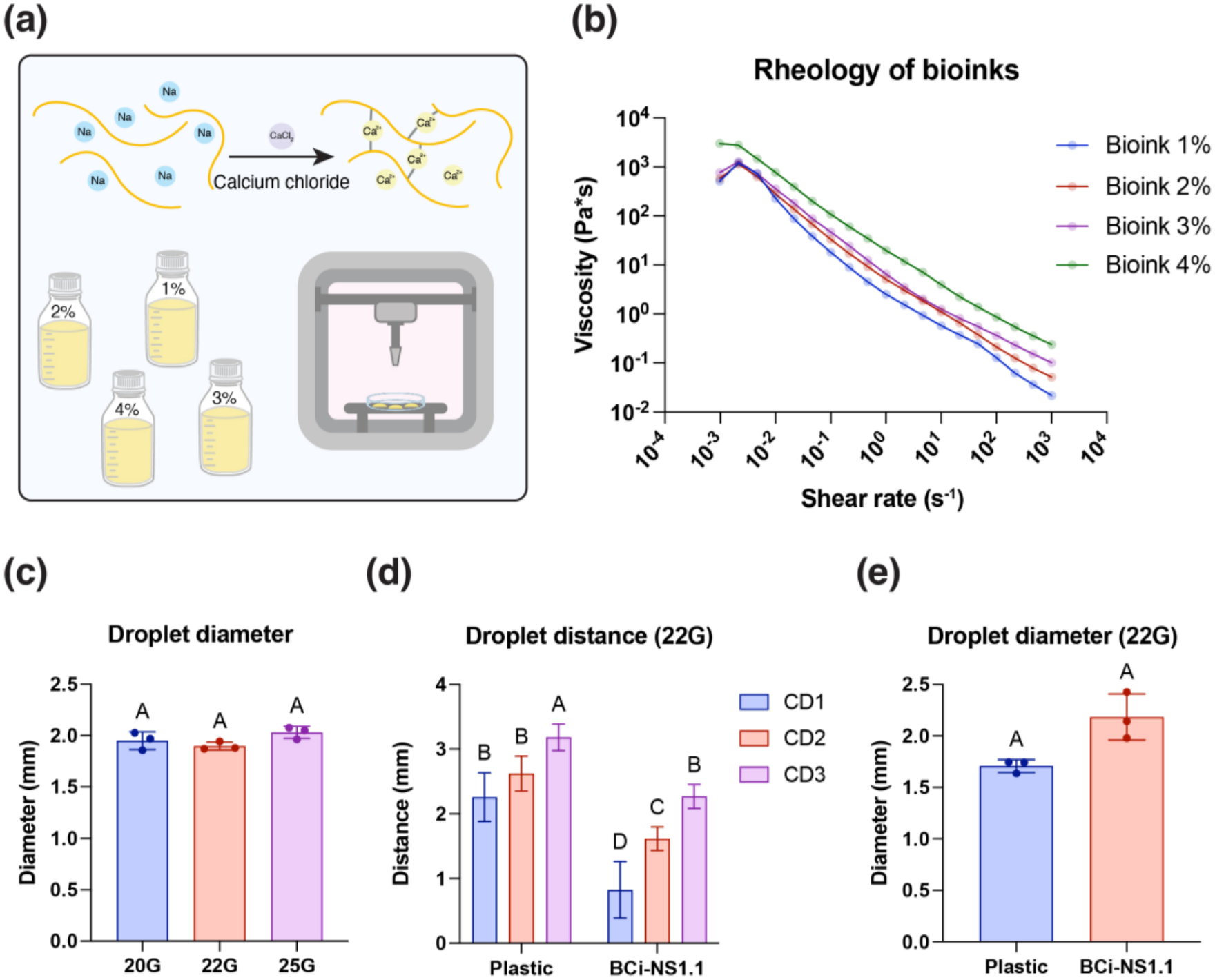
Optimization of bioink formulation and printing parameters for high-fidelity bacterial bioprinting. **(a)** Schematic overview of the alginate bioink preparation and droplet bioprinting workflow. **(b)** Rheological characterization of alginate bioink formulations (1%-4% sodium alginate supplemented with 0.4% CaCl_2_) and measured across a range of shear rates. **(c)** Droplet diameter following bioprinting of 3% alginate bioink using 20G, 22G, and 25G dispensing needles. **(d)** Measured droplet-to-droplet spacing at increasing coded distances (CD1 < CD2 < CD3) on plastic surfaces and BCi-NS1.1 cell monolayers. **(e)** Droplet diameter following deposition of 3% alginate bioink using a 22G dispensing needle onto plastic surfaces or BCi-NS.1.1 cell monolayers. Data are presented as mean ± SD. Statistical analyses were performed using ordinary one-way ANOVA (panel c), two-way ANOVA (panel d), and Welch’s t-test (panel e). Connecting letters indicate statistical groupings, where groups sharing a letter are not significantly different and groups assigned different letters are significantly different (p<0.05). Experiments were performed using three independent biological replicates with a minimum of three technical replicates per condition.

Next, printing fidelity was assessed by evaluating droplet spacing reproducibility using increasing coded distances (CD1-CD3) on plastic surfaces and BCi-NS1.1 cell monolayers. Coded distance refers to the programmed centre-to-centre spacing between droplets, whereas droplet-to-droplet distance refers to the experimentally measured edge-to-edge spacing. As expected, measured droplet-to-droplet distances increased with increasing coded distance and showed low variation between technical replicates (Fig. 1d). The minimum reproducible droplet-to-droplet distances achieved on BCi-NS1.1 cell monolayers were approximately 0.91 mm, 1.60 mm, and 2.25 mm for CD1, CD2, and CD3, respectively (Fig. 1d). To determine whether substrate properties influenced droplet morphology, droplet size was compared following deposition onto plastic surfaces and BCi-NS1.1 cell monolayers. Bioprinted droplets deposited on plastic surfaces exhibited an average diameter of approximately 1.7 mm with a variation of 3.6%, whereas droplets deposited on BCi-NS1.1 cell monolayers tended to exhibit larger diameters of approximately 2.2 mm with a variation of 10.3%, suggesting differences in droplet spreading between the two surfaces (Fig. 1e).

Based on these findings, the 3% alginate bioink together with the optimized printing parameters (22G needle and coded distances CD1-CD3) was selected for all subsequent experiments.

### Alginate-based bioinks preserve epithelial integrity and viability

To evaluate the suitability of alginate-based bioink formulations for ALI infection experiments, the biocompatibility of 1%, 2%, 3%, and 4% sodium alginate bioink formulations was assessed in ALI cultures and compared with PBS-treated controls (Fig. 2a). Bioinks were added to the apical surface of the ALI models and incubated for 14 hr, corresponding to the previously established incubation time for PAO1 infection of ALI cultures^15^. Epithelial integrity, inflammation, cytotoxicity, viability, and tissue morphology were evaluated by measuring transepithelial electrical resistance (TEER), interleukin-8 (IL-8) secretion, lactate dehydrogenase (LDH) release, live/dead staining, and immunofluorescence staining, respectively (Fig. 2a).

**Figure 2.**
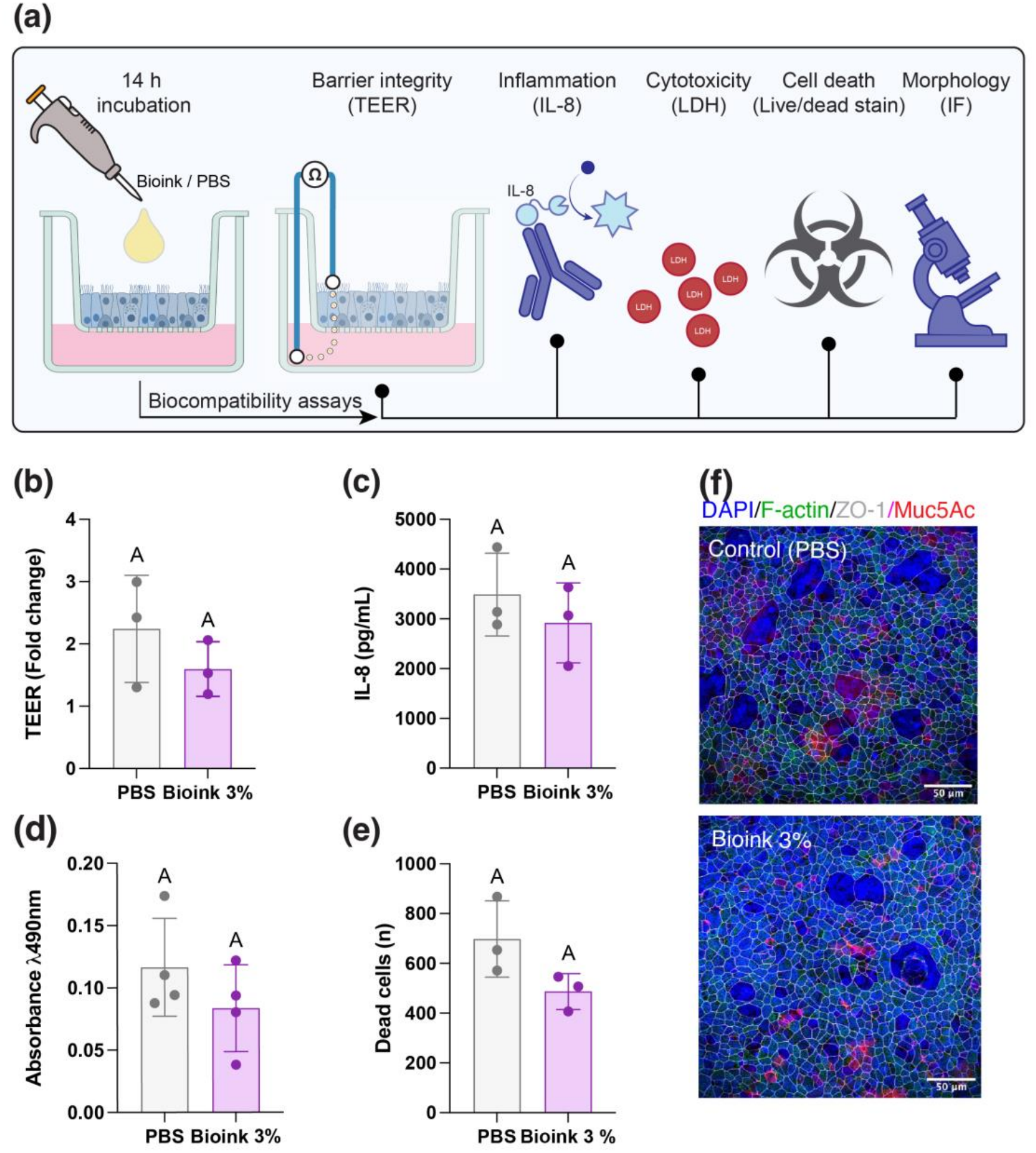
Biocompatibility assessment of alginate bioink formulations with human air-liquid interface (ALI) cultures. **(a)** Experimental workflow illustrating exposure of ALI cultures to 3% alginate bioink or PBS control for 14 hr, followed by assessment of epithelial integrity, inflammatory response, cytotoxicity, cell viability, and tissue morphology. **(b)** Transepithelial electrical resistance (TEER) measurements. **(c)** Interleukin-8 (IL-8) secretion. **(d)** Lactate dehydrogenase (LDH) release. **(e)** Quantification of dead cells. **(f)** Representative immunofluorescence images showing nuclei (DAPI, blue), cytoskeleton (F-actin, green), tight junctions (ZO-1, grey), and mucus-producing cells (MUC5AC, red). Data are presented as mean ± SD. Statistical analysis was performed using an unpaired *t*-test. Connecting letters indicate statistical groupings, where groups sharing a letter are not significantly different and groups assigned different letters are significantly different (p<0.05). Experiments were performed using three independent biological replicates.

Incubation with the selected 3% bioink formulation resulted in TEER measurements, IL-8 secretion, LDH release, and cell viability comparable to PBS-treated controls (Fig. 2b-e). Evaluation of the remaining bioink formulations (1%, 2%, and 4%) demonstrated similarly preserved epithelial integrity and low cytotoxicity, indicating broad compatibility of alginate-based bioinks with ALI cultures (Fig. S2a-c). While minor formulation-dependent differences were observed, including reduced cell death following exposure to 1% bioink and increased cell death following exposure to 2% bioink, cell viability remained high across all conditions and the 4% formulation remained comparable to PBS-treated controls (Fig. S2d).

Immunofluorescence staining demonstrated preservation of epithelial morphology, including an intact cytoskeleton and continuous tight junctions, following exposure to all bioink formulations, comparable to PBS-treated controls (Fig. 2f and Fig. S2e). Together, these findings demonstrate that alginate-based bioinks are compatible with differentiated airway epithelial cultures and that the selected 3% bioink formulation does not measurably affect the epithelial tissue integrity. While biocompatibility was comparable across the different bioink formulations, selection of the 3% bioink for subsequent experiments was driven primarily by printing performance rather than differences in epithelial compatibility.

### Bioprinting preserves infection outcomes in ALI cultures

To determine whether the printing process altered infection outcomes, ALI cultures were infected with PAO1 suspended in 3% alginate bioink and delivered either by bioprinting or conventional pipetting (Fig. 3a). Both bioprinted and conventionally inoculated infections induced increased IL-8 secretion relative to controls (bioink-only), with no significant differences observed between inoculation methods (Fig. 3b). Quantification of colony forming units (CFUs) revealed comparable bacterial burdens within the apical, tissue-associated (attached), and basolateral compartments following bioprinted and conventional inoculation (Fig. 3c). Similarly, TEER measurements were significantly reduced following both bioprinted and conventional inoculation compared with controls, while remaining comparable between inoculation methods (Fig. 3d). Immunofluorescence staining revealed comparable staining patterns following bioprinted and conventionally inoculated infections (Fig. 3e). Together, these findings demonstrate that bacterial bioprinting does not alter the measured host or bacterial infection outcomes in ALI cultures, supporting its use as a platform for controlled spatial infection studies.

**Figure 3.**
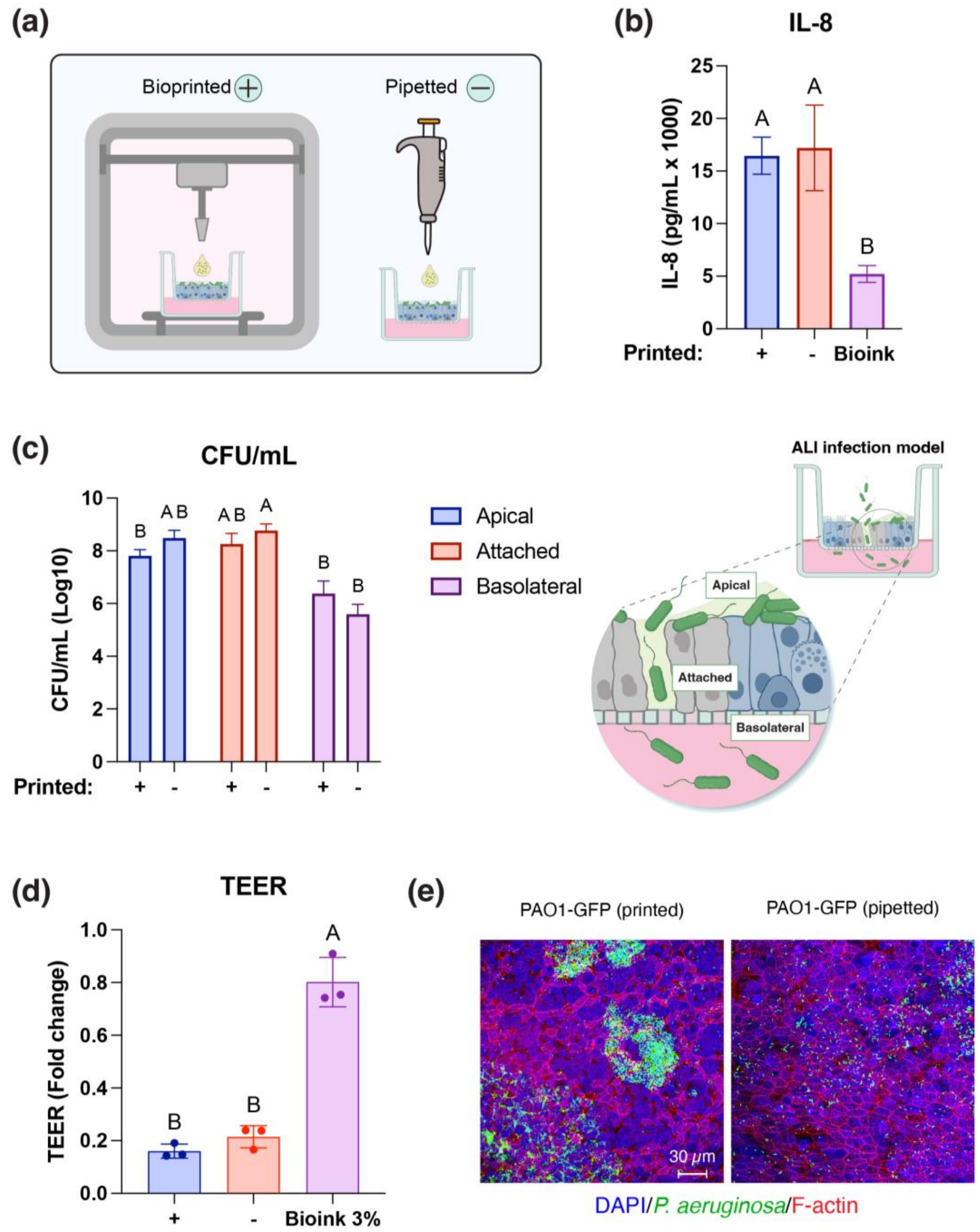
Bacterial bioprinting preserves infection outcomes in air-liquid interface (ALI) cultures. **(a)** Experimental workflow comparing bioprinted (+) and pipette-based (-) inoculation using *Pseudomonas aeruginosa* PAO1 delivered in 3% alginate bioink formulation. **(b)** Interleukin-8 (IL-8) secretion measured following bioprinted and pipette inoculated infections, compared with bioink-only controls. **(c)** Quantification of colony-forming units (CFUs) recovered from the apical, tissue-associated (attached), and basolateral compartment of ALI cultures following bioprinted and pipetted inoculation, compared with bioink-only controls. **(d)** Transepithelial electrical resistance (TEER) measurements following bioprinted and pipetted inoculation, compared with bioink-only controls. **(e)** Representative immunofluorescence images of ALI cultures following bioprinted and pipetted inoculation infection. Data are presented as mean ± SD. Statistical analyses were performed using ordinary one-way ANOVA (b, d) and two-way ANOVA (c). Connecting letters indicate statistical groupings, where groups sharing a letter are not significantly different and groups assigned different letters are significantly different (p<0.05). Experiments were performed using three independent biological replicates with a minimum of three technical replicates per condition.

## Discussion

Spatial organization is increasingly recognized as an important determinant of microbial behaviour, influencing bacterial communication, competition, adaptation, and community structure^2,4^. Despite growing appreciation of the importance of spatial organization during chronic airway infections, experimental approaches that allow for controlled positioning of bacterial populations within physiologically relevant airway models remain limited^8,9^.

In this study, we established a 3D droplet bacterial bioprinting platform that enables reproducible spatial deposition of bacterial populations onto differentiated human airway epithelial cultures grown in an ALI model. The platform allows controlled deposition of bacterial populations at defined millimetre-scale droplet-to-droplet distances. Importantly, while bioprinted and conventionally inoculated infections produced comparable infection outcomes when using the reference strain PAO1, these findings demonstrate that the printing process itself does not introduce substantial biological artefacts. The value of the platform therefore lies in its ability to spatially position bacterial populations at predefined locations, enabling investigations that cannot be achieved using conventional inoculation approaches.

A prerequisite for controlled bacterial bioprinting is the identification of bioink formulations that provide both reproducible printing behaviour and compatibility with the biological model^18,19^. Consistent with established principles of alginate-based bioprinting, increasing alginate concentration increased bioink viscosity while maintaining shear-thinning behaviour^18,24^. While higher viscosity may improve shape retention following deposition, excessive viscosity can compromise printability. The 3% alginate formulation provided a favourable balance between these properties, supporting reproducible droplet formation while avoiding nozzle clogging as that observed for the 4% alginate formulation. Alginate has long served as a matrix for modelling chronic *P. aeruginosa* infections and remains one of the most widely used biomaterials in bioprinting applications because of its tuneable mechanical properties, biocompatibility, and straightforward ionic crosslinking^18,19,25^. Consistent with these properties, the selected 3% alginate formulation was well tolerated by differentiated airway epithelial cultures, supporting its application as carrier matrix for bacterial deposition in the present study. Furthermore, selection of the 3% formulation was driven primarily by printing performance rather than differences in the epithelial compatibility. Collectively, these characteristics supported the application of alginate as a carrier matrix for bacterial deposition in the present study.

The optimized printing workflow enables reproducible droplet formation and controlled millimetre-scale separation of bacterial populations deposited onto ALI cultures. Previous investigations of spatial bacterial interactions have largely relied on structured agar systems, engineered hydrogels, or microfabricated environments that permit precise positioning of bacterial populations and have demonstrated profound effects of microscale structure on ecological interactions^2,4,26^. While these systems provided excellent spatial resolution, they lack many of the physiological properties provided when using ALI cultures, including mucus production, epithelial barrier function, and host responses. Conversely, ALI infection models have become increasingly important for studying host-pathogen interactions in a physiologically relevant setting. However, standard inoculation methods offer little control over initial spatial positioning^12–14^. Combining spatially controlled bacterial deposition with ALI cultures, the present platform bridges these experimental approaches, thus enabling investigation of microbial spatial organization within a host-relevant environment. Such spatial control may facilitate investigation of how initial bacterial positioning shapes microbial interactions and host-pathogen dynamics. While bacterial bioprinting onto epithelial cell monolayers has been reported, to our knowledge, the present study represents the first application of droplet-based bacterial bioprinting for controlled spatial positioning of bacterial populations directly onto differentiated airway epithelial cultures^22^.

An important finding was that bacterial bioprinted inoculation did not measurably alter infection outcomes compared with conventional inoculation. Bioprinted and pipette inoculated infections produced highly comparable biological outcomes, thus representing a critical validation of the platform, which should not in itself independently modify the underlying biological responses. The comparable infection outcomes observed here therefore indicate that the printing process itself does not substantially influence the measured infection metrics under the conditions tested. These findings provide confidence that future differences observed using this platform will reflect biological consequences of spatial organization and not technical artefacts introduced by bioprinting.

While the present study focused on validation using a single bacterial strain, the broader significance of the platform lies in its application to more complex microbial systems. Chronic airway infections frequently contain phenotypically diverse *P. aeruginosa* subpopulations, as well as polymicrobial communities occupying heterogeneous spatial niches^5–7^. Increasing evidence suggests that physical separation between neighbouring microbial populations may influence inter-bacterial communication, competition, adaptation, and responses to antimicrobial treatment^2,4,26^. The ability to position distinct bacterial populations at predefined distances on differentiated airway epithelia, thus provides a framework for addressing these questions in a physiologically relevant context.

Several limitations should be acknowledged. First, validation experiments were performed using the laboratory reference strain PAO1. Therefore, additional studies incorporating clinical isolates and distinct subpopulations will be required to evaluate how spatial positioning influences the dynamics between strains or bacterial species during infection. Furthermore, although the printing workflow was optimized using *P. aeruginosa* PAO1, additional optimization of bioink composition and printing parameters may be required when working with highly mucoid clinical *P. aeruginosa* isolates or other microbial species. A second practical consideration relates to the minimum droplet volume achievable with the bioprinting platform employed here. The system imposed a minimum droplet volume of 1 µL, necessitating the use of a lower bacterial inoculum than originally anticipated. Consequently, infection experiments were performed using conditions established for low-dose infection. Despite this adaptation, infection outcomes remained robust and reproducible, demonstrating that the platform is compatible with physiologically relevant low-inoculum infection models. Moreover, the employed bioprinting platform is commercially available, thus making it more accessible to users outside of the bioprinting engineering field. Third, the spatial resolution achieved in the presented platform is within the millimetre range and therefore does not match the micrometre-scale precision attainable in certain engineered microbial systems^4^. In addition, bacterial growth and migration following deposition may influence the extent to which the initially imposed spatial arrangement is maintained over time. While such systems offer high spatial resolution, they lack the structural, physiological, and barrier properties of differentiated airway epithelia. Moreover, the primary objective of the present study was not to achieve maximal spatial resolution, but rather to achieve controlled spatial organization on a differentiated airway epithelial model. We note that smaller droplet volumes and higher spatial resolution can be achieved using other bioprinting technologies and may therefore enable further refinement of spatial precision while maintaining compatibility with host-relevant infection systems.

### Conclusion

In conclusion, we developed and validated a droplet-based bacterial bioprinting platform that enables controlled spatial deposition of *P. aeruginosa* onto differentiated human airway epithelial cultures without compromising epithelial integrity or altering infection outcomes. By introducing spatial control into physiologically relevant airway infection models, this approach establishes a foundation for future studies investigating how microbial spatial organization shapes bacterial behaviour, microbial interactions, and host-pathogen dynamics during chronic respiratory infections.

## Acknowledgments

The BCi-NS1.1, basal Cell Immortalized-NonSmoker 1.1, was a kind gift from Professor, MD, Ronald G. Crystal lab (Weil Cornell Medical College, New York, USA)^27^. The authors would like to thank Professor Kristoffer Almdal, (DTU Chemistry, Technical University of Denmark, Lyngby, Denmark), for providing access to equipment to carry out rheological characterization studies. The research was funded by a Challenge Grant from the Novo Nordisk Foundation (Grant no.: NNF19OC0056411) and a grant from the John and Birthe Meyer Foundation (2022) to Helle Krogh Johansen. Sing Teng Chua and Michael Kühl acknowledge additional support from the Novo Nordisk Foundation (Grant no. NNF24OC0094451) and the Villum Foundation (Grant no. VIL50371 & VIL57413; MK).

## Author contributions

Conceptualization, S.M., H.K.J.; methodology, S.F., A.M.R.L., S.M., H.K.J.; software, S.F., G.S.; validation, S.F., A.M.R.L., G.S., A.F.M., S.M., H.K.J.; formal analysis, S.F., A.M.R.L., G.S.; investigation, S.F., A.M.R.L., G.S.; visualization, S.F., A.M.R.L., G.S., A.F.M.; resources, J.E., M.K., S.M., H.K.J.; writing – original draft, S.F., A.M.R.L.; writing – review and editing, S.F., A.M.R.L., G.S., A.F.M., S.T.C., J.E., M.K., S.M., H.K.J.; supervision, A.M.R.L., G.S., S.T.C., J.E., M.K., S.M., H.K.J.; funding acquisition, M.K., S.M., H.K.J.

## SUPPLEMENTARY INFORMATION

### Supplementary figures

**Figure S1.**
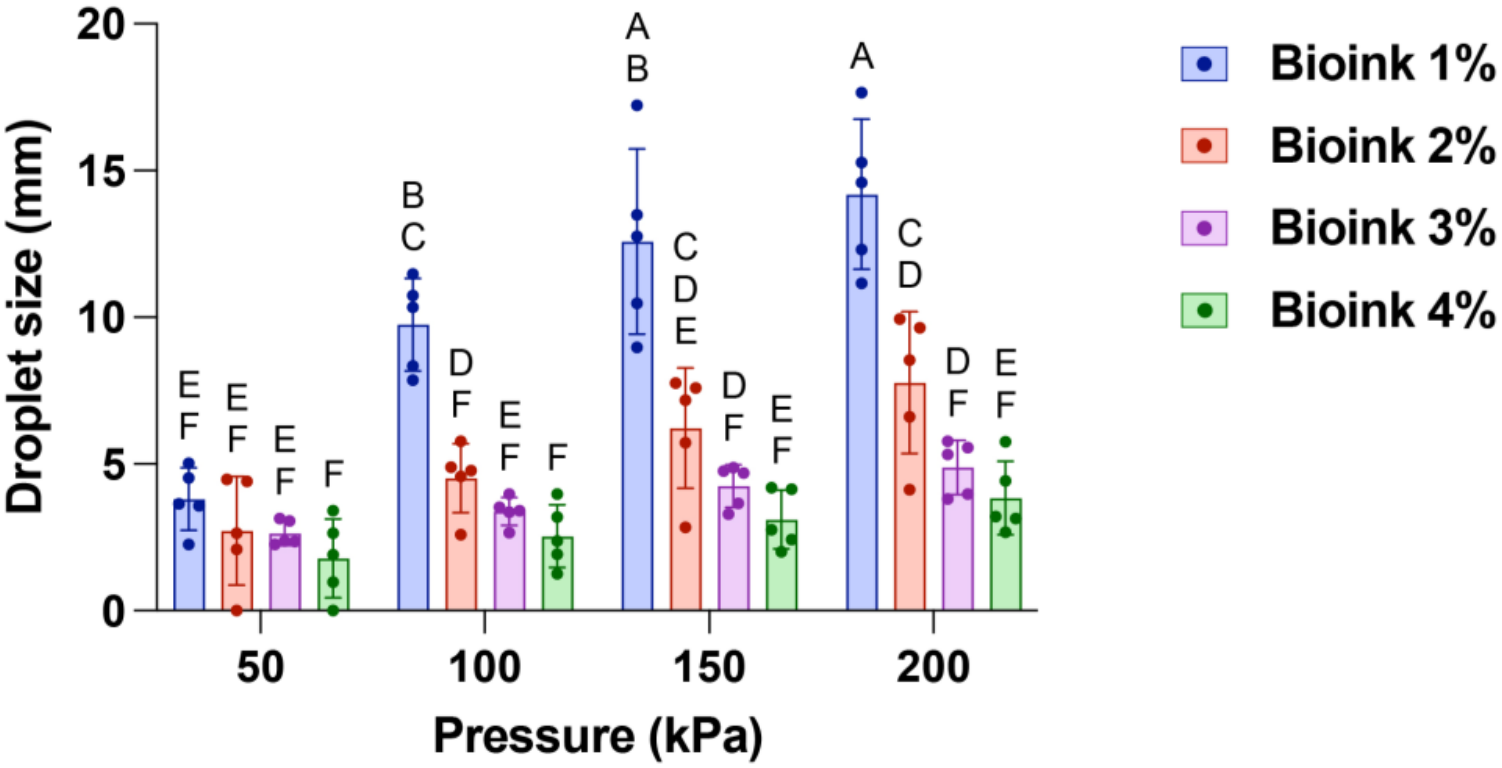
Influence of pneumatic printing pressure and alginate concentration on droplet formation. Droplet diameter was quantified for 1%, 2%, 3%, and 4% alginate bioink formulations printed at pressures of 50–200 kPa using a 27G dispensing needle. Increasing printing pressure resulted in larger droplet diameters, whereas increasing alginate concentration generally reduced droplet size. Data are presented as mean ± SD. Statistical analysis was performed using ordinary one-way ANOVA. Connecting letters indicate statistical groupings (p < 0.05). Experiments were performed with a minimum of three technical replicates.

**Figure S2.**
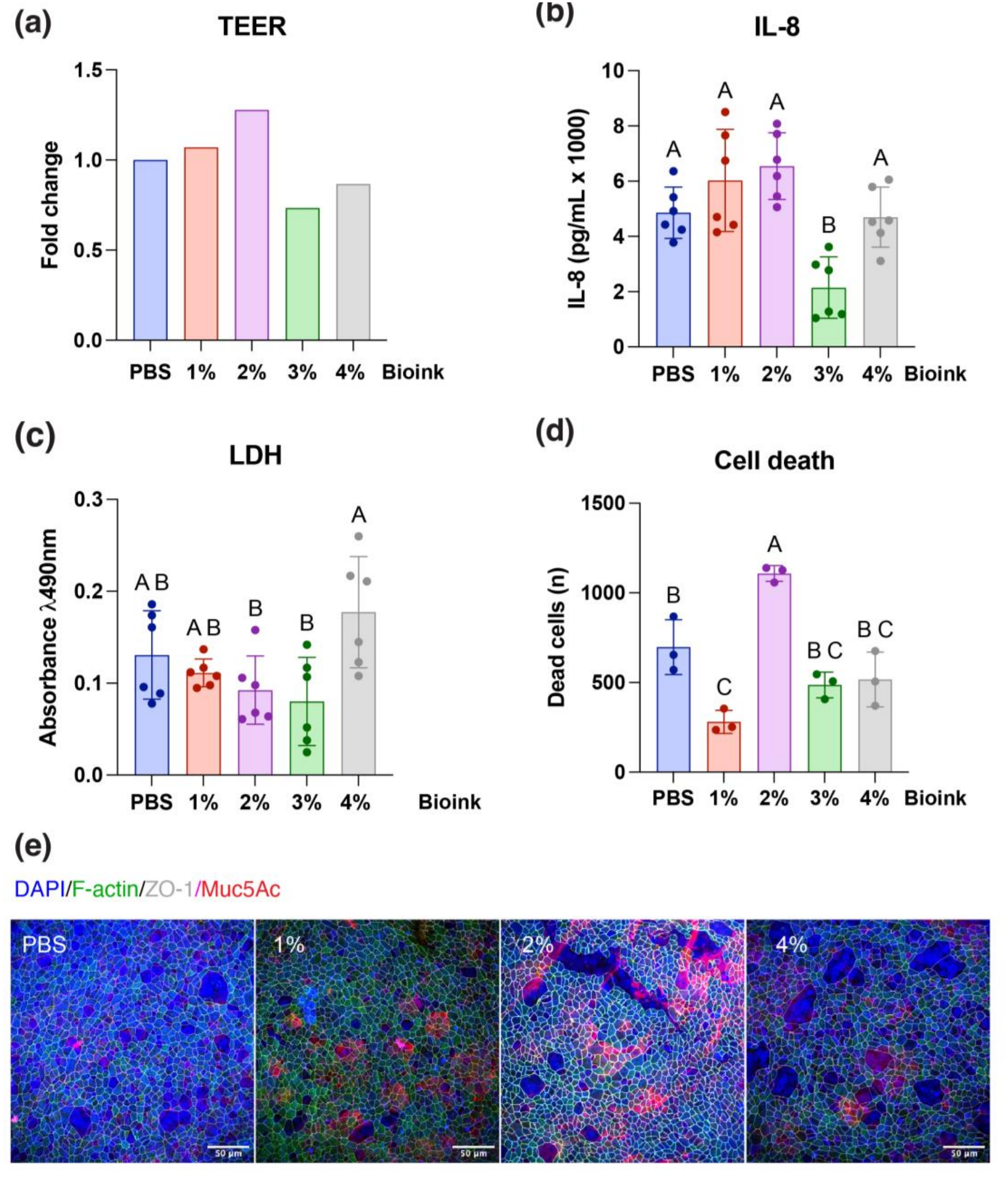
Biocompatibility assessment of additional bioink formulations in air-liquid interface (ALI) cultures. **(a)** Transepithelial electrical resistance (TEER) measurements following exposure to 1%, 2%, 3%, and 4% alginate bioink formulations, reported as fold change relative to PBS-treated controls. **(b)** Interleukin-8 (IL-8) secretion. **(c)** Lactate dehydrogenase (LDH) release. **(d)** Quantification of dead cells following LIVE/DEAD staining. **(e)** Representative immunofluorescence images of ALI cultures exposed to 1%, 2%, or 4% alginate bioink formulations and PBS-treated controls, showing nuclei (DAPI, blue), cytoskeleton (F-actin, green), tight junctions (ZO-1, grey), and mucus-producing cells (MUC5AC, red). Data are presented as mean ± SD. Statistical analysis was performed using ordinary one-way ANOVA. Connecting letters indicate statistical groupings, where groups sharing a letter are not significantly different and groups assigned different letters are significantly different (p < 0.05). Experiments were performed using three independent biological replicates with a minimum of three technical replicates per condition.

## Supplementary Methods

## Methods S1 – Pneumatic droplet bioprinting

Droplet formation was assessed for alginate bioink formulations (1–4%). Bioink formulations were loaded into syringes and printed through a 27G blunt dispensing needle under pressures ranging from 50–200 kPa. Printing was performed at 37°C. Droplets were deposited onto plastic surfaces and droplet diameter was quantified by light microscopy using ImageJ. Experimental pressure settings were selected based on previously reported methodologies^1^.

## Methods S2 – G-code for bioprinting optimization experiments. Purpose

This G-code script was used during optimization of the bacterial bioprinting workflow to evaluate droplet formation, positional accuracy, and reproducibility of alginate-based bacterial bioinks on differentiated human airway epithelial cultures. The script enabled deposition of bacterial droplets at predefined coordinates while maintaining constant extrusion parameters and stage movement conditions.

### Printing strategy

The script controls movement of the bioprinter printhead and synchronized extrusion of bacterial bioink to generate individual droplets at defined positions on the printing substrate. Sequential droplets were deposited according to a pre-defined coordinate matrix, allowing assessment of:

- Droplet morphology
- Droplet diameter
- Positional accuracy
- Centre-to-centre droplet spacing
- Printing reproducibility across multiple locations

### Printer settings

Bioprinting was performed using BIO X Gen 2 bioprinter (CELLINK) equipped with a syringe extrusion printhead. The printhead temperature was maintained at 37°C throughout printing. Droplets were deposited by lowering the needle to 0.5 mm below the starting Z-position, followed by extrusion of 1 µL bioink droplets using an extrusion rate of 22,000 nL s^-1^. After deposition, the nozzle remained stationary for 3 s before retraction and movement to the next coordinate. The needle was subsequently raised to 1.0 mm, and a 2 s pause was incorporated between printing steps.

The following parameters were maintained constant throughout optimization experiments:

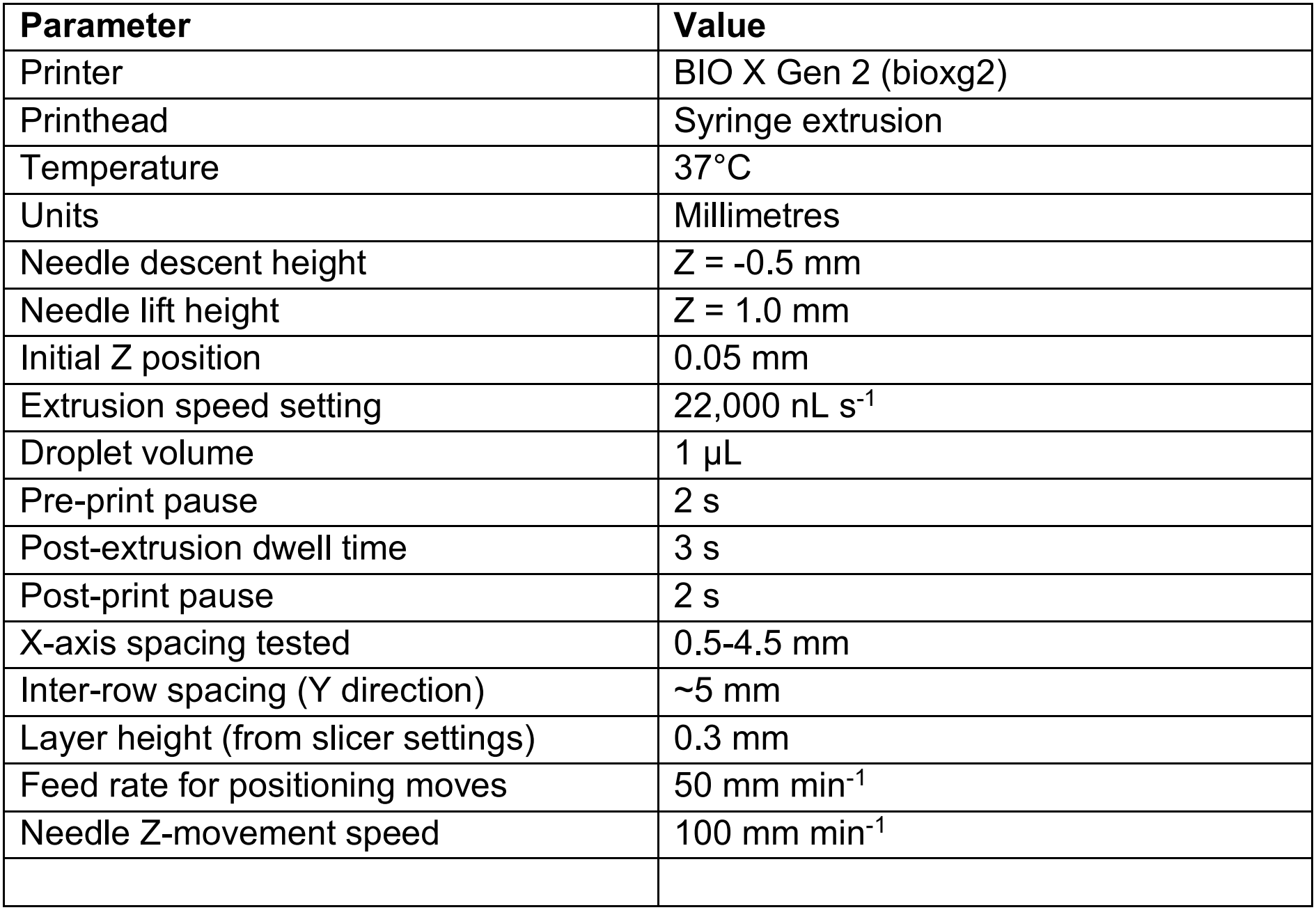

| **Parameter** | **Value** |
|---|---|
| Printer | BIO X Gen 2 (bioxg2) |
| Printhead | Syringe extrusion |
| Temperature | 37°C |
| Units | Millimetres |
| Needle descent height | Z = -0.5 mm |
| Needle lift height | Z = 1.0 mm |
| Initial Z position | 0.05 mm |
| Extrusion speed setting | 22,000 nL s<sup>-1</sup> |
| Droplet volume | 1 µL |
| Pre-print pause | 2 s |
| Post-extrusion dwell time | 3 s |
| Post-print pause | 2 s |
| X-axis spacing tested | 0.5-4.5 mm |
| Inter-row spacing (Y direction) | ~5 mm |
| Layer height (from slicer settings) | 0.3 mm |
| Feed rate for positioning moves | 50 mm min<sup>-1</sup> |
| Needle Z-movement speed | 100 mm min<sup>-1</sup> |

### Workflow

1. The printhead was moved to the designated starting position.
2. Extrusion was initiated for a predefined time interval.
3. A single bacterial droplet was deposited.
4. Extrusion was stopped.
5. The printhead moved to the next coordinate position.
6. The process was repeated until all target coordinates had been printed.

### Source code availability

The complete G-code script used for this procedure is provided as Supplementary Data File S1.

## Methods S3 – G-code for bioprinting of single bacterial droplets onto differentiated airway epithelial cultures

### Purpose

This G-code script was used to deposit a single bacterial droplet onto differentiated human airway epithelial cultures grown at the air-liquid-interface. This script enables precise and reproducible placement of bacteria suspended in alginate bioink at a predefined location on the epithelial surface for infection experiments. This printing strategy was used to compare bioprinted inoculation with conventional inoculation by pipetting and to assess whether the bioprinting process influence measurable infection outcomes.

### Printing strategy

The script controls movement of the bioprinter printhead and synchronized extrusion of bacterial bioink to deposit a single droplet at a predefined location. The printhead was positioned above the target coordinate, lowered to the printing height above the epithelial culture, and a first empty extrusion was performed followed by a second droplet extrusion and deposition. The two droplet extrusions were performed with defined pause intervals. Following deposition, the printhead was retracted.

### Printer settings

Bioprinting was performed using the BIO X Gen 2 bioprinter (CELLINK) equipped with a syringe extrusion printhead. The printhead temperature was maintained at 37°C throughout printing. Following an initial equilibration period, the printhead was moved to the target coordinate (X = 6.5 mm), lowered to the printing height, and bacterial bioink was deposited through two sequential extrusion events., Following deposition, the nozzle was retracted from the epithelial surface and a final pause period was incorporated prior to completion of the printing sequence.

The following parameters were maintained constant throughout optimization experiments:

| **Parameter** | **Value** |
|---|---|
| Printer | BIO X Gen 2 (bioxg2) |
| Printhead | Syringe extrusion |
| Temperature | 37°C |
| Units | Millimetres |
| Target X-position | 0.05 mm |
| Needle descent height | Z = -16.75 mm |
| Needle lift height | Z = 18 mm |
| Extrusion speed setting | 22,000 nL s<sup>-1</sup> |
| Number of extrusion cycles | 2 |
| Commanded droplet volume per cycle | 1 µL |
| Pre-print pause | 2 s |
| Inter-extrusion pause | 5 s |
| Post-print pause | 5 s |
| Feed rate for positioning moves | 50 mm min<sup>-1</sup> |
| Needle Z-movement speed | 100 mm min<sup>-1</sup> |
| Layer height (from slicer settings) | 0.3 mm |

### Workflow

1. The printhead was moved to the designated printing position above the epithelial culture.
2. A 2-second equilibration pause was performed.
3. The needle was lowered to the predefined printing height.
4. A first empty droplet was extruded.
5. A 5-second pause was allowed.
6. A second droplet extrusion containing bacteria was performed at the same location.
7. A 5-second pause was allowed for the stabilization of the printed droplet.
8. The printhead was retracted from the culture surface.
9. A final pause was incorporated before termination of the printing sequences.

### Source code availability

The complete G-code script used for this procedure is provided as Supplementary Data File S2.

